# From model averaging to deep learning: precision dosing of amoxicillin in intensive care

**DOI:** 10.64898/2026.12.18.775225

**Authors:** Mihály Leiwolf, Nicolas Gregoire, Jean-Baptiste Woillard, Vincent Aranzana-Climent

## Abstract

Model averaging addresses the question of model selection for model-informed precision dosing (MIPD) by combining individual predictions from multiple population pharmacokinetic (PopPK) models. Beyond model averaging, machine learning (ML) and deep learning (DL) methods with different levels of interpretability are increasingly explored for MIPD.

Our objective was to compare and evaluate PopPK model averaging, ML (XGBoost) and DL (neural network (NN), long short-term memory (LSTM) network, semi-mechanistically-informed neural network (SMINN)) *a posteriori* MIPD methods on simulated data based on their capacity to predict secondary PK parameters (AUC, C_max_, C_min_) for amoxicillin.

Comparison of direct predictive performance is biased by the different level of complexity in the prediction tasks. Averaging and direct endpoint approaches (XGBoost, NN) had an accuracy (median absolute percentage error) of 4-20 %, whereas, time series methods (LSTM, SMINN) in most cases, achieved slightly lower predictive performance, but in some instances, surpassed averaging and direct endpoint methods, especially NN. Time series methods, especially those which are ODE-based have better extrapolability and are more interpretable. In addition, SMINN can estimate primary PK parameters, and in most cases with higher accuracy and less bias compared to averaging.

Although in most instances, SMINN was overtaken by direct endpoint methods for representative test data, it showed greater extrapolability and interpretability due to the incorporated mechanistic elements. SMINN’s potential was demonstrated to compete with model averaging after further optimization.

**Author summary:** Model-informed precision dosing optimizes dosing regimens based on patient characteristics and measured plasmatic drug concentrations using mathematical models. The current gold standard approach, known as model averaging, combines several population pharmacokinetic models by assigning weights to each model according to its ability to describe the individual patient’s data. Machine learning methods are increasingly being explored for precision dosing; however, the application of deep learning remains limited, and comprehensive comparisons of population pharmacokinetic, machine learning, and deep learning approaches are still lacking.

Therefore, we developed and evaluated machine learning and deep learning approaches with different levels of complexity for the case study of amoxicillin dosing in intensive care. We are among the firsts to investigate deep learning-based alternatives to Bayesian estimation for precision dosing. In particular, we developed a new approach called semi-mechanistically informed neural network which combines the flexibility of a data-driven neural network with the scientific consistency of semi-mechanistic population pharmacokinetic modelling.

We aimed to identify the contexts-of-use in which each approach performs best, thereby helping professionals select the best-suited method for a given setting. In addition, this work provides a basis for the further development of these approaches and their systematic evaluation across other molecules and clinical scenarios.

## Introduction

Therapeutic drug monitoring (TDM) increasingly relies on model-informed precision dosing (MIPD), which has led to the development of a growing number of population pharmacokinetic (PopPK) models for this purpose.(1) However, as these models are usually developed in small (≤ 50 subjects(2)) cohorts with specific characteristics, their applicability is often limited to special clinical situations and patient groups.(3) Consequently, empirically selecting an appropriate model would require knowledge of the original development cohort and the predictive performance of each model. Model averaging addresses this by automatically combining individual predictions from multiple models. A few days after hospital admission, when at least one TDM-concentration is available model weights can be calculated based on individual likelihood. This likelihood-based model averaging was successfully implemented in several clinical scenarios, consistently outperforming single models, and hence becoming the gold standard of *a posteriori* MIPD.(3–6)

In parallel, artificial intelligence (AI) and machine learning (ML) methods are increasingly explored for MIPD applications. An example for the combination of multiple PopPK models and ML is a XGBoost algorithm trained on data simulated from 6 PopPK models to predict vancomycin area under the curve (AUC) based on TDM-concentrations and covariates.(7) This approach gave similar results to PopPK models for both the simulated and the external clinical validation data in terms of mean percentage error (MPE) and root mean squared error (RMSE). This direct endpoint ML approach to predict secondary PK parameters based on covariates and TDM-concentrations is increasingly common.(8–10)

Besides these classical ML methods, another ML approach is deep learning (DL) that is based on neural networks (NNs) with multiple layers of non-linear processing to automatically learn hierarchical feature representations and the prediction function, allowing more compact and effective modeling of complex nonlinear relationships. (11) DL has been shown to outperform ML methods such as random forest or penalized regression(12), however direct comparisons of ML and DL in the field of pharmacometrics are limited, and these approaches remain uncommon in MIPD. An example of a direct endpoint DL method is the prediction of warfarin dose based on patient characteristics and therapeutic international normalized ratio (INR) with 36.4 % of predicted doses that were within 20 % of the true warfarin dose.(13)

In addition to direct endpoint methods, time-series approaches can be used to predict entire concentration curves. For example, an even less frequently applied NN architecture is the long short-term memory (LSTM), a recurrent NN designed to model long-term dependencies in sequential data,(14) is therefore well suited for modeling time-dependent outputs such as time-concentration profiles. For example, a LSTM network predicted trough tacrolimus concentrations within 30 % of the actual values for 88.5 % of time points in post-lung transplantation patients.(15)

However, AI presents the black box problem, meaning that the mechanisms by which input features inform predictions are not transparent.(16) This lack of interpretability can limit trust in these models in a medical setting. When the PK of a drug is already well described by several available PopPK models, incorporating existing mechanistic knowledge into the data-driven learning process in the form of physics-informed neural networks (PINNs) can increase interpretability and generalizability.(17,18) In PINNs, physics refers to known governing equations that are embedded in the model such as ordinary differential equations (ODEs) describing the structural PopPK submodel. The residuals calculated with the help of these equations are included in the loss function, thereby constraining the NN’s predictions to remain consistent with the known PK principles. Although this approach is theoretically well suited for TDM, where PK knowledge is well known, but the available data are often sparse, its application to MIPD has only recently begun. A physics-informed LSTM (PI-LSTM) was developed for MIPD of polymyxin B in intensive care unit (ICU).(19) The model estimated individual drug concentrations, population-level PK parameters, and quantified prediction uncertainty for simulated data. In this PI-LSTM, PK knowledge was not incorporated through ODEs, but using a physics-informed loss comprising mechanistic components like physiological boundaries for parameters or enforcing the elimination constant = 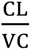 relationship. Although the PopPK model both estimated primary PK parameters and predicted concentrations with higher accuracy, the PI-LSTM demonstrated complementary strengths like uncertainty quantification and automatic covariate weighing.(19)

The objective of this study was to perform a systematic evaluation of the current gold standard approach (PopPK model averaging) and these ML methods of increasing complexity: direct endpoint (XGBoost, NN), non-ODE-based time series (LSTM), and ODE-based time series (semi-mechanistically informed neural network (SMINN)). This evaluation was conducted in the context of *a posteriori* precision dosing of amoxicillin in ICU and was based on the capacity of these methods to predict primary and secondary PK parameters (AUC, C_max_, C_trough_). Performance was quantified by median absolute percentage error (MdAPE), the number of necessary TDM-concentrations for optimal performance, and dose extrapolability.

## Results

### One TDM-concentration

Concerning direct endpoint approaches, when only a single trough TDM-concentration was available, XGBoost and averaging showed comparable accuracy for C_min_ prediction, with MdAPE values of approximately 4 % (Fig 1). XGBoost outperformed model averaging for C_max_ (8.2 % vs. 10.9 % MdAPE) and AUC prediction (5.8 % vs 7.2 %). NN performed worse than both model averaging and XGBoost, with the exception of C_max_, where it showed comparable performance (MdAPE of 11.8 %). Results for the single models are shown in the Supplementary Materials (*Figs S1 and S2*).

**Fig 1.**
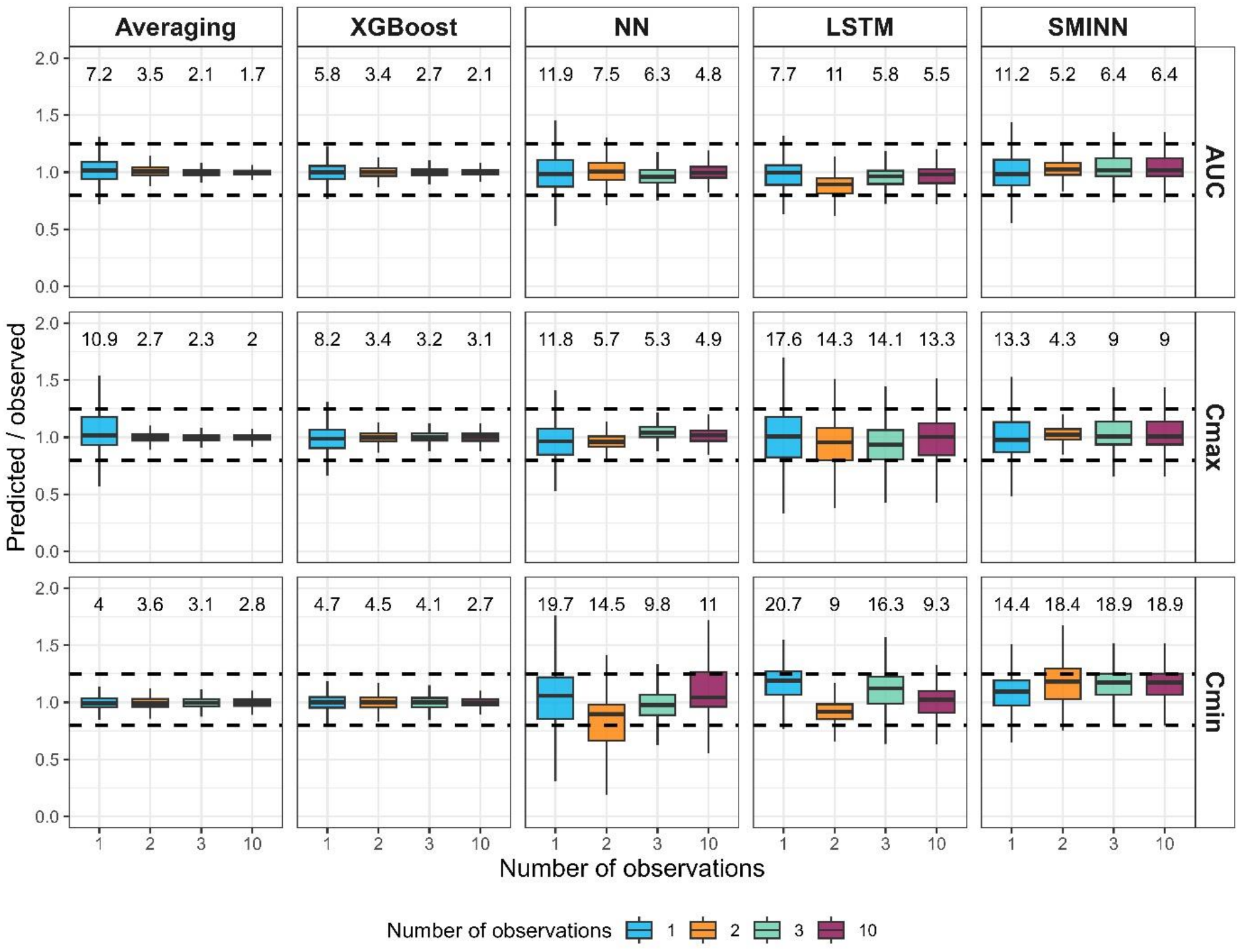
The ratio of predicted and ground truth (observed) secondary pharmacokinetic parameters for the test data. The number above the boxplots indicates the median absolute percentage error in %. The first TDM-concentration is trough, the second is C_max_ and the third is 0.5 h after C_max_.

Fig 2 shows that the time-series deep learning methods can adequately describe the typical time-concentration profiles for different subjects and dosing regimens. Regarding the time-series methods’ performance, SMINN achieved MdAPE values of 11.2 % for AUC, 13.3 % for C_max_, and 14.4 % for C_min_. Compared to SMINN, LSTM exhibited lower predictive performance with the exception of AUC prediction.

**Fig 2.**
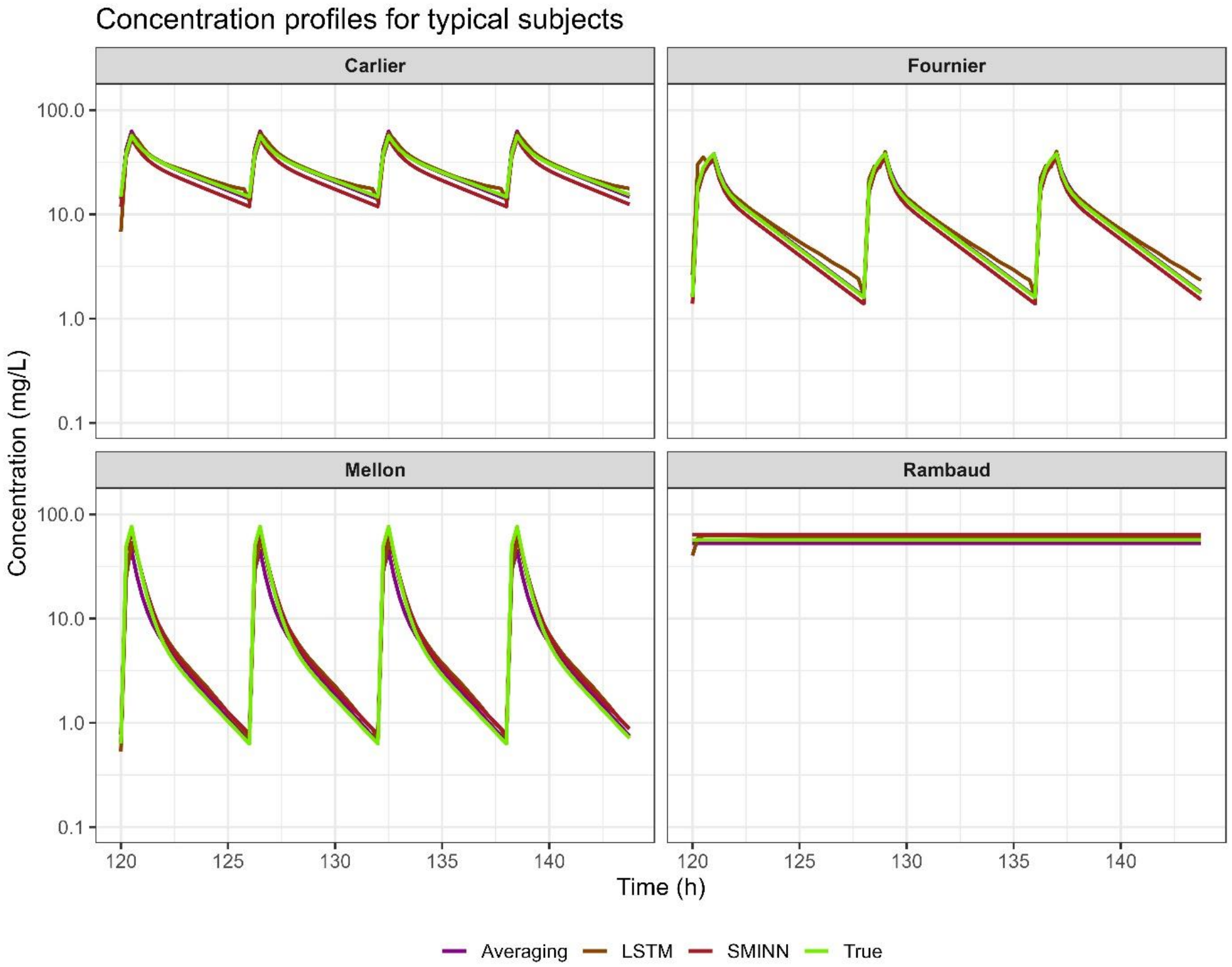
Time-concentration profiles for typical subjects of each cohort (having the mean/median values of each covariate) for 1 TDM-concentration.

Although model averaging achieved the best overall performance, stratification by model cohort (Fig 3) revealed that SMINN predicted C_max_ more accurately than model averaging in two of the four cohorts (Fournier and Mellon) and AUC in one cohort (Mellon). Regarding direct endpoint prediction methods, SMINN outperformed NN for several parameters across different cohorts, but surpassed XGBoost in only one instance. It’s especially in the Rambaud cohort with continuous infusion where averaging reaches maximal performance, SMINN, however, underperforms compared to the intermittent infusion cohorts. For AUC and C_max_, subjects with augmented renal clearance are another group where SMINN surpasses averaging (*Fig S3* in Supplementary Materials).

**Fig 3.**
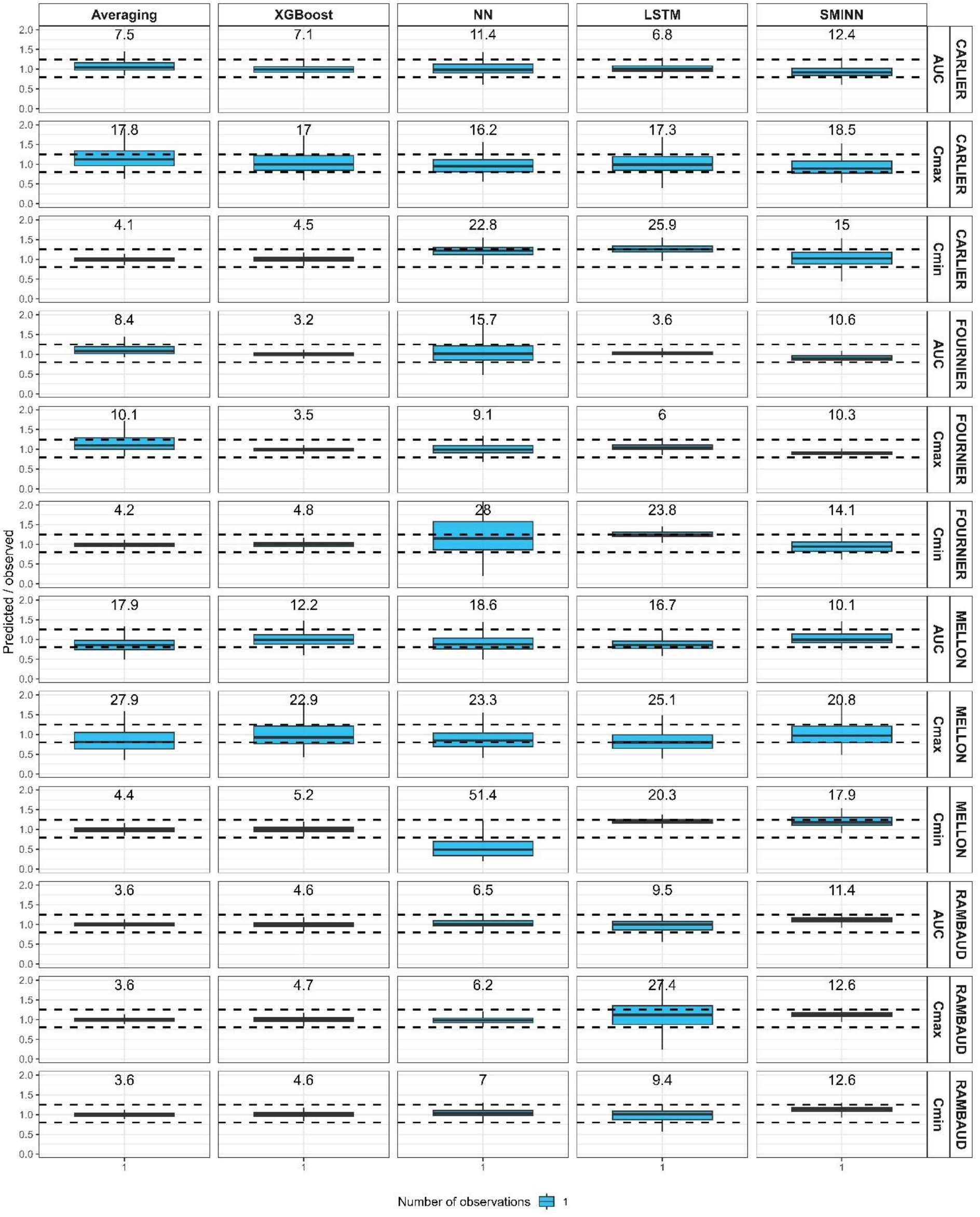
The ratio of predicted and ground truth (observed) secondary pharmacokinetic parameters for one trough TDM-concentration for the test data stratified by model cohort. The number above the boxplots indicates the median absolute percentage error in %.

### Multiple TDM-concentrations

As illustrated in Fig 1, overall, predictive performance improved gradually as additional TDM-concentrations were incorporated. For C_max_, the inclusion of the second TDM-concentration, collected at t_max_, resulted in a pronounced improvement in prediction accuracy, with performance largely plateauing after the incorporation of three TDM-concentrations. LSTM and SMINN were the least sensitive to the number of TDM-concentrations. The proportion of correctly predicted secondary PK parameters increases more markedly with the number of TDM-concentrations for the Rambaud cohort (not shown).

Overall, even when 10 TDM-concentrations were incorporated, no convergence in performance was observed across the different methods.

### Primary PK parameter prediction

Only ODE-based methods can predict primary PK parameters. Despite their lower overall predictive performance, SMINN generally provided more accurate and substantially less biased estimates of the primary PK parameters compared to PopPK averaging (Fig 4). SMINN showed lower mean percentage errors (MPEs) compared with model averaging for VC (14.3 % vs 33.2 %) and CL (2.21 % vs 2.52 %). For the half-life as well, SMINN also demonstrated substantially lower bias, with an MPE of 1.64 % versus −5.48 % for averaging.

**Fig 4.**
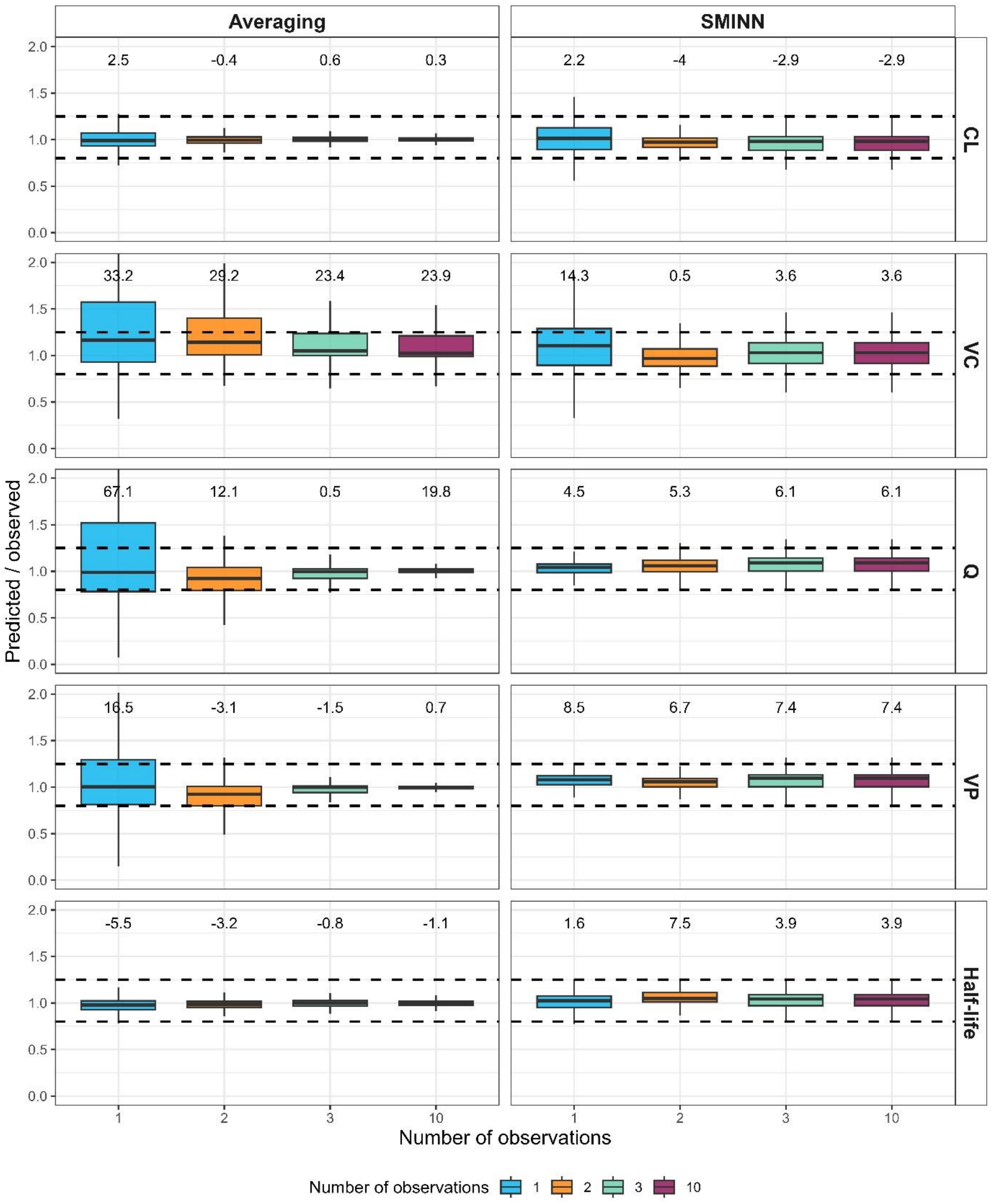
The ratio of predicted and ground truth (observed) primary pharmacokinetic parameters (clearance (CL), central volume (VC), intercompartmental clearance (Q), peripheral volume (VP), half-life) predicted by model averaging and semi-mechanistically-informed neural network (SMINN) for the test data. The number above the boxplots indicates the mean percentage error in %. The first TDM-concentration is trough, the second is C_max_ and the third is 0.5 h after C_max_.

Both model averaging and SMINN compensated the individual biases and inaccuracies of single models by making more accurate and less biased predictions, especially for primary PK parameters (Fig S2 in Supplementary Materials).

### Dose extrapolability

The extrapolability of the ML methods to unseen scenarios was assessed by evaluating their ability to predict AUC in a test dataset where all doses during the prediction interval were reduced by 50 %, thereby testing whether the models could account for dose linearity. As shown in Fig 5, when no dose changes were included in the training data, only the ODE-based SMINN accurately predicted AUC, with predicted-to-observed AUC ratios close to 1. LSTM, which uses the complete concentration-time profile but without ODEs overestimated AUC by approximately 70 %. XGBoost and NN predicted nearly twice the true AUC, demonstrating their inability to capture the principle of dose linearity.

**Fig 5.**
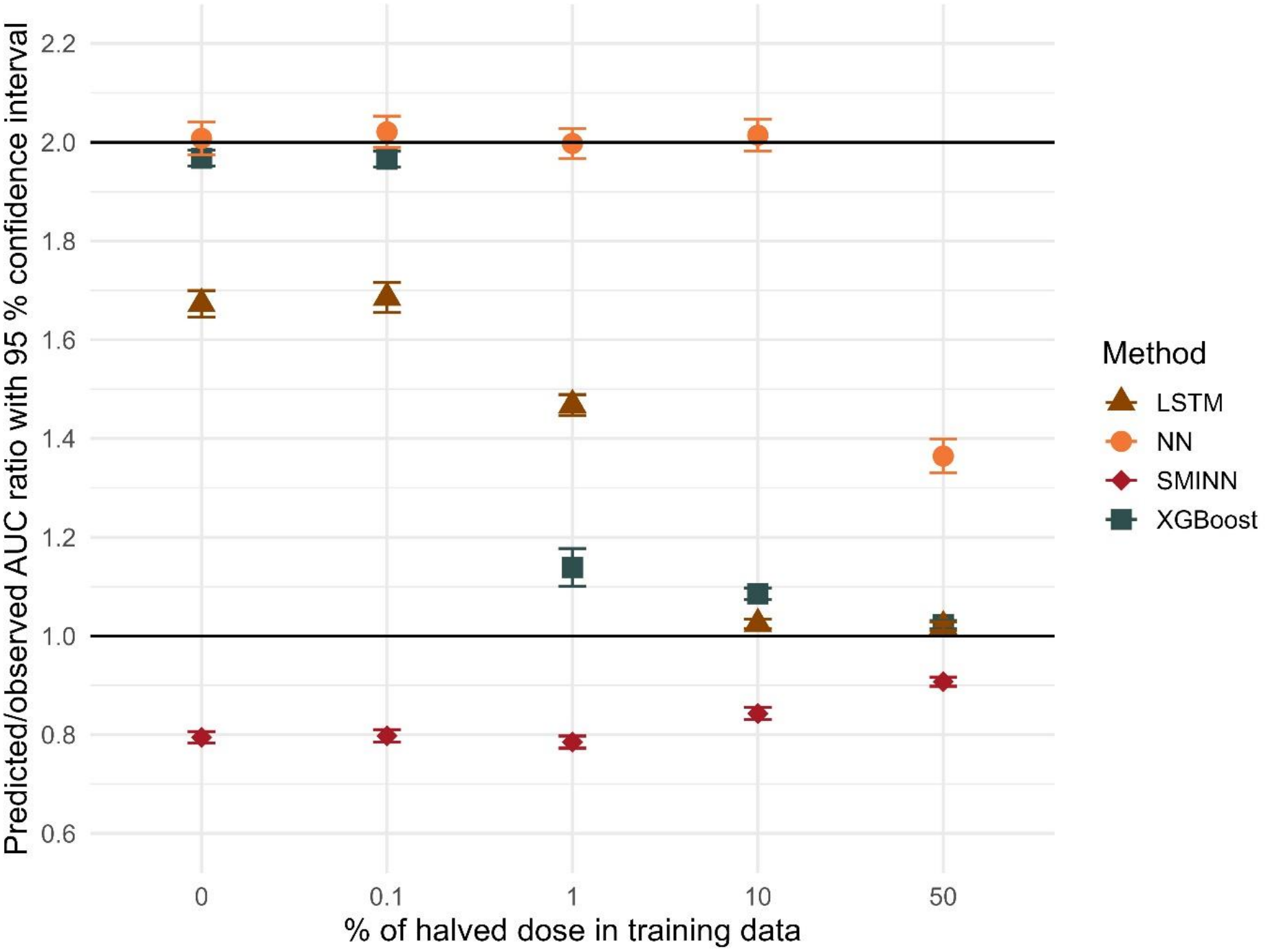
The ratio of predicted and ground truth AUC by the machine learning methods for a training data where all the doses have been halved for the prediction interval in the test data with 95 % confidence interval. The methods have been trained on data with different proportions of dose change representations. A ratio of 1 indicates perfect AUC prediction.

The sensitivity of these methods to the training data was investigated by progressively introducing subjects with dose reductions into the training set. For the LSTM, the AUC overestimation decreased by approximately 30 % after the inclusion of only 1 % of subjects with dose changes and disappeared when 10 % of the training subjects experienced a dose reduction. XGBoost also required only 1 % of dose-change examples to substantially reduce its AUC overprediction AUC overprediction, however for NN more than 50 % of dose reduction is necessary in the training data, as it overestimated AUC even when trained on 50 % of subjects had a halved dose.

## Discussion

PopPK model averaging and multiple ML methods with different levels of interpretability (direct endpoint, time series with or without ODE) were evaluated in the context of *a posteriori* MIPD. The evaluation was performed on simulated data based on their capacity to predict primary and secondary PK parameters.

A direct performance comparison is biased by the fact that the evaluated methods do not solve tasks of equivalent complexity. It is easier for XGBoost to predict only one target compared to the DL methods which have to optimize their performance for the prediction of three secondary PK parameters. The choice of having three target parameters was guided by mechanistic considerations and by the objective of maintaining comparability with model averaging. However, when PopPK or ML methods cannot simultaneously satisfy all target variables, improvements in some variables due to an additional TDM-concentration may come at the expense of deterioration in others (*Fig S4* in Supplementary Materials). Future development with only one target variable may increase performance while preserving clinical relevance as these three secondary PK parameters are usually not used at once for a molecule in hospital practice. In addition to the different targets, the direct prediction of secondary PK parameters by NN is simpler than predicting an entire concentration-time profile by LSTM. The SMINN is even more demanding, as it must simultaneously estimate the primary PK parameters and reconstruct the concentration-time profile while satisfying the constraints imposed by the ODE.

Given these differences in the prediction task, it is unsurprising that in several instances, time-series DL approaches are overtaken by direct endpoint methods, especially XGBoost, when the test data is representative of the training conditions. This apparent disadvantage of SMINN, however, is offset by the greater extrapolation capability and interpretability due to the mechanistic elements incorporated in the model. As demonstrated in the dose-change experiment, SMINN successfully captured PK behavior under conditions not encountered during training. This is primarily due to the ODE and not the prediction of a complete time-series, as LSTM only moderately surpassed direct endpoint methods in terms of extrapolability. Therefore, SMINN can be more reliably applied to unseen doses, however extrapolation to unseen dosing schemes can be more difficult (*Fig S5* in Supplementary Materials). Although XGBoost exhibited more limited extrapolation ability, it can be easily adapted to new scenarios by adding only a small amount of data representative of that scenario to the training set. The time-series method without primary PK parameter supervision (LSTM) combines the disadvantages of time-series and direct endpoint methods in the form of relatively low predictive performance and extrapolability.

Both PopPK averaging and SMINN can compensate the single models’ individual biases and inaccuracies. However, in this simulation-based framework, PopPK-based approaches have an advantage as ML methods are trained on the output of PopPK models and these models are evaluated against their own assumptions. Due to the lack of high-quality real-world data, these approaches were not externally validated using clinical data in this study. Nonetheless, to approximate an external validation setting using simulated data, a cross-validation was conducted with training the methods in three cohorts and testing on the fourth (the results of this cross-validation are detailed in the Supplementary Materials). With the notable exception of NN whose performance decreased considerably and slighter deteriorations for SMINN and averaging in certain cases, most methods maintained performance comparable to that observed when evaluated under conditions representative of their training. (*Fig S6* in Supplementary Materials). These results provide encouraging evidence regarding these approaches’ generalizability, but do not substitute a clinical external validation. Further testing, especially on clinical data, would allow to further evaluate extrapolability and to identify situations where SMINN outperforms model averaging like it was the case in the current study for subjects receiving intermittent infusion or having augmented renal clearance when only one TDM-concentration was available – or in the contrary to observe its underperformance.

Several challenges commonly associated with PINNs(20) appear to be mitigated in the SMINN framework presented here. In particular, the interpretability of the inverse problem of estimating the underlying PK parameters from concentration observations is improved through explicit supervision of the primary PK parameters. Rather than treating these parameters as latent variables and optimizing only the concentration prediction error, the addition of a loss function term on these parameters resulted in relatively accurate and unbiased estimation of the primary PK parameters. Although the resulting composite loss function decomposes the optimization into multiple objectives, these objectives are coupled through the PK model. Consequently, parameter estimation and concentration prediction reinforce one another, in contrast to a framework where a neural network predicts primary PK parameters which are subsequently propagated to ODE and concentration-predictions do not inform primary PK parameter prediction (see Supplementary Materials). Still, the training of SMINN can be difficult, hence a more thorough exploration of stopping criterions or learning rate schedulers could have improved the results. In addition, these time-series methods, may have difficulty handling residual error, as their training is guided by the latent true concentrations, whereas their input contains TDM observation(s), the latter being subject to measurement error. A promising perspective could be to increase flexibility by integrating the SMINN framework with a Kalman filtering approach(21), to improve robustness to measurement noise and structural model uncertainty.

Another important consideration is the applicability of the SMINN across different structural models. In this study, although all four PopPK models formally had the same structural model (two compartments with linear elimination), Rambaud was essentially monocompartmental. Better performance was achieved after improving parameter identifiability by fixing intercompartmental clearance (Q) and peripheral volume of distribution (VP) to a very small value, demonstrating that SMINNs can be successfully adapted to different nested structural models. However, identifiability issues remained for VC, a parameter that cannot be estimated from steady-state concentrations obtained during continuous infusion, and due to the interconnected training framework, its inaccurate estimation may propagate to impair concentration predictions. This limitation likely explains the lower performance in the Rambaud cohort, as well as its greater sensitivity to the number of TDM-concentrations. Indeed, reconstructing the concentration-time profile from sparse observations is inherently easier for continuous infusion than for intermittent dosing, making the prediction more dependent on the amount of available concentration data. Extending the SMINN framework to non-nested structural models, however, is substantially more challenging, as the problem effectively becomes one of model selection.

The applicability of the evaluated ML methods is largely conditioned on the context in which they are used. The lower performance of the NN compared with XGBoost suggests that, for problems of relatively low complexity, the use of deep learning may not provide additional benefit and can be less efficient. For direct endpoint methods, predictive performance is highly dependent on the representativeness of the training set with respect to the test data. Under representative conditions, these methods can even outperform the reference approach, model averaging. However, their performance deteriorates drastically when applied to scenarios that differ from those encountered during training. The non-ODE-based time-series method, LSTM, is similarly affected by the representativeness of the training data and, in addition, showed relatively poor predictive performance even under representative conditions. In contrast, ODE-based time-series methods can be applied more reliably in non-representative scenarios owing to their superior extrapolability. Although they did not consistently outperform model averaging, overall, they exceeded its performance for AUC and C_max_ prediction in several scenarios, particularly when only a limited number (1) of TDM concentrations were available and the measured concentration differed from the parameter to be predicted (e.g., predicting C_max_ from a measured trough concentration). C_min_ prediction for the one sample scenario favoured the PopPK models, as the first TDM-concentration was always collected at trough. Further evaluation using a greater diversity of sampling times could therefore help assess the interpolation capabilities of the SMINN between TDM time points.

The feasibility of the application of new DL approaches to *a posteriori* MIPD was demonstrated in this article. Although PopPK model averaging showed the best global performance, the fact that its performance is matched or even surpassed by DL methods in certain scenarios encourages further development and evaluation of these approaches.

## Materials and Methods

### PopPK models

Four PopPK models developed in adults were identified for amoxicillin. The four identified models, referred to by the name of the first author of the article, are:

- Carlier(22) developed on ICU patients
- Fournier(23) on ICU burn patients
- Mellon(24) on obese, but otherwise healthy subjects
- Rambaud(25), a non-parametric model developed on ICU patients with infective endocarditis, approximated using a parametric model by converting mean absolute weighted deviation of parameters to log-normal inter-individual variability. Rambaud was the only model developed on continuous infusion.

Model implementation was validated by the reproduction of simulation results (presented in our previous article.(26))

### Database for method development

Virtual subject simulation is described in detail in our *a priori* MIPD article(26). In brief, a database of 4000 virtual subjects was simulated using the four PopPK models (one cohort of 1000 patients per model). Original model development cohorts were reproduced by simulation of covariates from the summary metrics in the articles and correlations derived from MIMIC-IV, an ICU dataset comprising over 16000 patients(27). Covariates included those present in the original models or variables describing the model cohorts (serum creatinine (CREAT), body weight (WT), age, sex, ICU, burn status, obesity).

### Simulation of concentrations

The four PopPK models were implemented in *mrgsolve* version 1.5.2(28). The dosing regimens corresponding to the original articles were used for the simulations. (Table S1 in Supplementary Materials).

Steady-state trough concentrations were simulated: Training and ground truth concentrations were simulated without residual error and the concentrations representing the TDM-concentrations used for *a posteriori* estimation were simulated with residual error. The same combined residual error was used for all four models resulting in a coefficient of variation of approximately 10 % (details in Supplementary Materials).

The database was divided into training (67 %) and test (33 %) data.

### Number of TDM-concentrations

1, 2, 3, and 10 TDM-concentrations were tested. The TDM-concentrations were incorporated in the following order corresponding to routine care application: trough concentration, maximal concentration (at the end of the infusion) and half hour after the end of the infusion from the same dosing occasion then, with intervals of 0.5 or 1 hour until the end of the dosing interval.

### *A posteriori* methods

#### PopPK model averaging

Model averaging was implemented in R using the *mapbayr* package (version 0.10.0). Based on the available TDM-concentrations, the objective function value (OFV) was calculated for each of the models for each subject. This goodness-of-fit criterion was used to calculate fractional individual model weight of *i^th^* model relative to a set of *n* models(29):

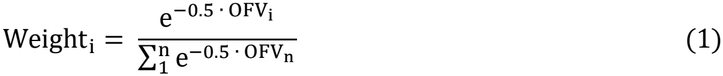

Based on these weights, the models’ individual predictions were combined.

#### Machine learning and deep learning methods

For the ML methods, hyperparameters were tuned using 5-fold cross-validation separately for each model fitted to different number of TDM-concentrations (1, 2, 3 or 10). Hyperparameters are reported in Tables S2-5 in the Supplementary Materials. Log mean squared error was used for the loss function. For the deep learning methods, the stopping criterion was defined as three successive iterations of a lower loss decrease than 0.001. XGBoost was developed in the *tidymodels*(30) (version 1.3.0) workflow in R and the DL algorithms in Python version 3.12.10 using PyTorch, TensorFlow and scikit-learn.

### Direct endpoint methods

#### XGBoost

The model was trained using covariates (WT, CREAT, ICU, OBESE, AGE, SEX, and BURN), dosing scheme (infusion duration, dose, and interdose interval), the TDM-concentrations and their corresponding time after dose as predictors. In contrast with the other evaluated methods, XGBoost allows only one target variable, an independent model was developed for each log-transformed secondary PK parameter (AUC, C_max_, C_min_) targeted. Hyperparameters were tuned based on mean average error and stratified by the dosing scheme (defined by dose, infusion duration and interdose interval).

#### Neural network

A single model was developed for the three target variables at once (AUC, C_max_, C_min_) with the same predictors as those used for XGBoost. The model included ADAM optimizer, and the chosen activation function was rectified linear unit (ReLU).

### Non-ODE-based time-series method

#### LSTM

The predictors included the seven covariates, the infusion rate to account for the dosing scheme and the predicted concentration of the previous time step to provide temporal continuity in the concentration profiles. TDM-concentrations were provided to the model as static predictors and also through an encoder consisting of a feed-forward neural network that transformed the concentration history into a latent feature representation, which was subsequently combined with the patient covariates and used by the LSTM for prediction. Loss was calculated on a complete 24-hour time-concentration curve (from 120 to 144 h after the first dose) with time steps of 0.25 h. Although the reference concentration profile contained measurements every 0.25 h, these values were used exclusively to compute the training loss. During inference, the model only received the covariates, infusion rate, encoded TDM-concentrations and the previous predicted concentration. The model predicted a 24-hour time-concentration curve with the same time steps of 0.25 h and secondary PK parameters were derived from this curve.

### ODE-based time-series method

#### Semi-mechanistically-informed neural network

We developed a new version of PINN, called SMINN, where ODEs do not merely guide the NN training through residual calculation, but directly predict the concentrations based on primary PK parameters predicted by the NN. This architecture, therefore, combines data-driven primary PK parameter estimation with an explicit mechanistic model for concentration prediction. A SMINN, however, is not only a NN-based primary PK parameter and subsequent ODE-based concentration prediction model, but due to a composite loss function, both tasks are jointly optimized, making primary PK parameter estimation and concentration prediction intrinsically interconnected. In the SMINN illustrated in *Fig 6*, the four primary PK parameters are predicted by a NN using the same predictors as those used in the previously described NN and XGBoost models. The ReLU activation function was used in the model and the learning rate was scheduled during training using adaptive plateau reduction consisting of a reduction of 50 % after two epochs without improvement. The first component of the global loss function was computed from the differences between the predicted and ground-truth primary PK parameters. Although in theory, all four models are bicompartmental, Rambaud is essentially a monocompartmental model that was developed exclusively on continuous infusion exhibiting parameter identifiability issues and a VP of only 0.12 L. Therefore, the ground truth Q and VP of this model were set to 0.001 L/h and 0.001 L respectively. The predicted primary PK parameters were subsequently used as inputs to a Runge-Kutta fourth-order ODE solver to simulate a 24-hour concentration-time profile. An additional data loss was calculated between the predicted 96-point concentration-time profile and the ground truth individual predictions.

**Fig 6.**
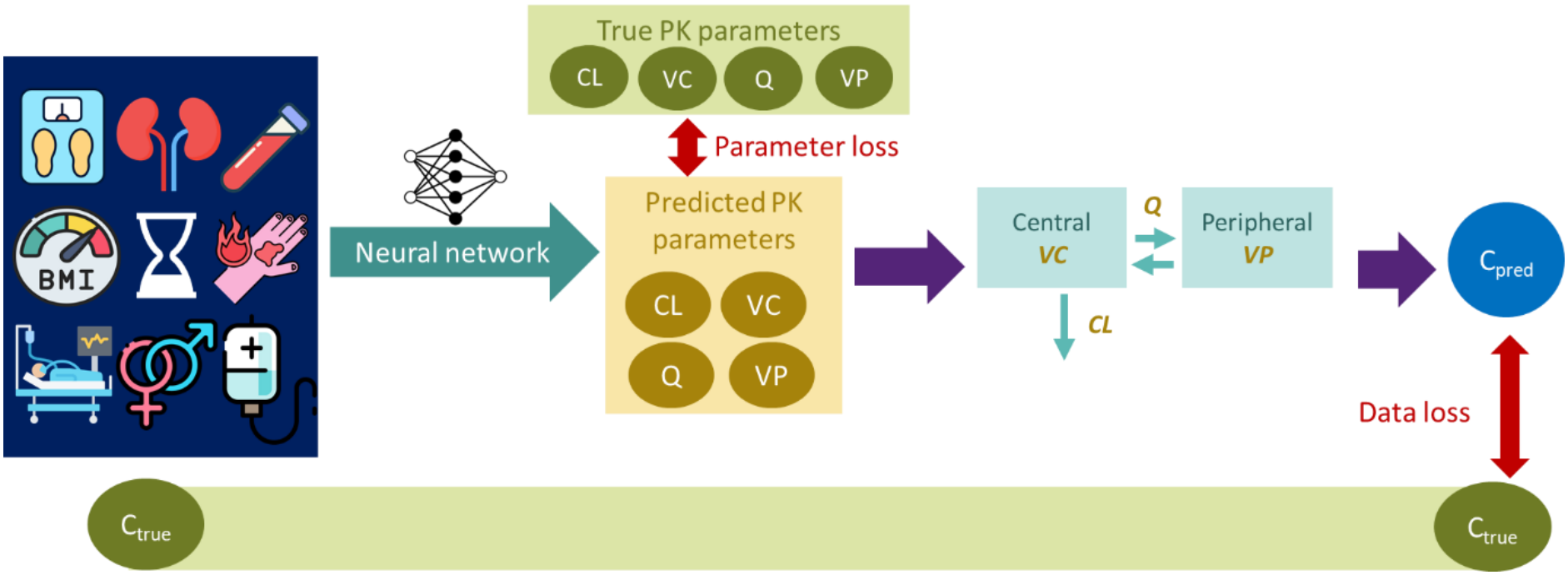
Illustration of the semi-mechanistically-informed neural network (SMINN). A neural network predicting primary PK parameters is connected to an ODE solver. Loss is calculated based on the differences between the ground truth and predicted primary PK parameters and the complete time-concentration profiles.

#### Evaluation criteria

Method performance was calculated on the test data using MdAPE between predicted (PRED) and ground truth (OBS) secondary PK parameters.

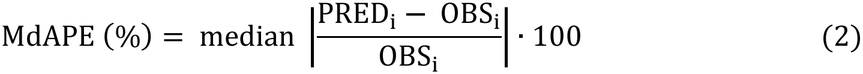

For primary PK parameters, bias was quantified using MPE:

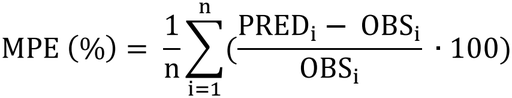

C_min_ values below 0.5 mg/L, corresponding to both the mode and median of the lower limits of quantification across the four models, were excluded from the MdAPE calculation. Additionally, the percentage of concentrations correctly predicted to be below 0.5 mg/L was determined (result provided in Supplementary Materials – Fig S7).

#### Dose extrapolability

For all test subjects, the dose administered during this interval was reduced by 50 %, and the ML models were tasked with predicting the corresponding AUC. Extrapolation performance was evaluated using the ratio of the predicted to the true AUC. A ratio close to 1 indicates that the model successfully accounted for the dose reduction and dose-linearity, whereas a ratio close to 2 suggests that the dose change was not reflected in the prediction.

To investigate the sensitivity of the models to the training data, an additional experiment was performed. 0.1 %, 1 %, 10 %, and 50 % of the original training subjects were replaced by equivalent subjects receiving a halved dose, thus individual concentrations were halved also. The extrapolation experiment described above was then repeated for each modified training dataset.

#### Cross-validation

In lieu of external validation, a cross-validation study was conducted, where the methods were trained on three of the four simulated model development cohorts, and tested on the fourth one. Similarly, model averaging was based on three models, to make predictions for the fourth model’s cohorts. (The results for this cross-validation are presented in the Supplementary Materials.)

## Supplementary Materials

- All data, codes and results are available at the GitHub repository https://inserm-u1070-phar2.github.io/amoxicillinAPosterioriopenMIPDPaper/
- Supplementary Materials – Additional methodology details and results

Fig S1. The ratio of predicted and ground truth (observed) secondary pharmacokinetic parameters for the test data. The number above the boxplots indicates the median absolute percentage error in %. The first TDM-concentration is trough, the second is C_max_ and the third is 0.5 h after C_max_.

Fig S2. The ratio of predicted and ground truth (observed) primary pharmacokinetic parameters (clearance (CL), central volume (VC), intercompartmental clearance (Q), peripheral volume (VP), half-life) predicted by single models, model averaging and semi-mechanistically-informed neural network (SMINN) and neural network-ordinary differential equations (NN-ODE) for the test data. The first TDM-concentration is trough, the second is C_max_ and the third is 0.5 h after C_max_.

Fig S3. The ratio of predicted and ground truth (observed) secondary pharmacokinetic parameters for one trough TDM-concentration for the test data stratified by renal function (Augmented renal clearance (ARC): CRCL > 130 ml/min; chronic kidney disease (CKD) stage 1: CRCL 90-130 mL/min; CKD stage 2: CRCL 60-90 mL/min; CKD stage 3: CRCL 30-60 mL/min; CKD stages 4-5: CRCL < 30 mL/min). The number above the boxplots indicates the median absolute percentage error in %.

Fig S4. The ratio of predicted and ground truth (observed) primary and secondary pharmacokinetic parameters for one (left panel) and two (right panel) concentration samples for different methods. The methods were trained in the Fournier, Mellon, and Rambaud cohorts and evaluated on the Carlier cohort.

Fig S5. The ground truth (green) and semi-mechanistically-informed neural network (SMINN)-predicted concentration profiles for a subject in the Rambaud cohort. The SMINN was trained on the Carlier, Fournier, and Mellon cohorts.

Fig S6. The ratio of predicted and ground truth (observed) secondary pharmacokinetic parameters for the pooled cross-validation test data. The number above the boxplots indicates the median absolute percentage error in %. The first TDM-concentration is trough, the second is C_max_ and the third is 0.5 h after C_max_.

Table S1. Simulated dosing schemes based on dosing schemes found in the original articles distributed based on model cohorts and CRCL values. For Rambaud, continuous infusion was administered, while for the other models, intermittent/extended infusion.

Table S2. XGBoost hyperparameters for all targets and number of concentration samples.

Table S3. Neural network hyperparameters for different number of concentration samples. Batch size was fixed to 32.

Table S4. Long-short term memory network hyperparameters for different number of concentration samples. Batch size was fixed to 32.

Table S5. Semi-mechanistically-informed neural network hyperparameters for different number of concentration samples. Batch size was fixed to 32.

Fig S7. The percentage of incorrect predictions that a concentration is below 0.5 mg/L. The first TDM-concentration is trough and the second is C_max_.

